# Mutational phenotyping reveals germline protection and immune-associated mutagenesis in *Arabidopsis thaliana*

**DOI:** 10.64898/2026.12.08.772339

**Authors:** Chandler A. Sutherland, Ksenia V. Krasileva

## Abstract

The mutation rate is a composite phenotype, determined by exposure to DNA damage, errors in replication, and the efficiency and fidelity of repair. Each of these processes varies with development, genotype, environment, and physiology, but measuring their effects requires quantifying rare mutational events at high resolution. Duplex consensus sequencing allows for mutations to be accurately measured from individual DNA molecules, making newly arising mutations a measurable phenotype within a single generation. We applied NanoSeq, a highly accurate duplex consensus sequencing method, to *Arabidopsis thaliana*, identifying 7,180 single nucleotide variants (SNVs) and 4,303 small insertion-deletions (indels) across four tissues, two photoperiods, and seven mutant genotypes. Although plants lack a strictly segregated germline, pollen showed 3.6-fold lower SNV and 8.4-fold lower indel rates than leaves from the same plant and was not significantly different from mutation accumulation estimates. Long-day grown leaves had higher somatic mutation rates driven by C>T substitutions, showing photoperiod control of somatic mutation accumulation. Loss of the mismatch repair protein MSH2 increased SNV and indel rates 55- and 79-fold, respectively, producing a mutation spectrum highly similar to mismatch repair disruption in experimental systems across kingdoms. Loss of the DNA damage response kinase ATM and the nucleotide excision repair protein CSA1 showed mutation rate increases in distinct contexts. Three autoimmune lines showed modest but significant increases in the somatic SNV rate. With mutation as a newly accessible phenotype, we observe protection of the plant germline genome, conservation of repair signatures across kingdoms, and immune activation as a likely contributor to somatic mutation.

## Introduction

Mutations provide the raw variation on which natural selection can act. New mutations are produced through errors in replication and DNA damage, and their fate is shaped by efficacy of DNA repair and the developmental trajectory of their host cells. Each of these mechanisms leaves recognizable footprints on the *mutation spectrum*: the distribution of mutations across genomic sequence contexts. Mutation rates and spectra vary across species,^1,2^ populations,^3^ tissues,^4^ and across the genome itself,^5,6^ but our mechanistic understanding of this variation is limited by the rarity of mutations. *Arabidopsis thaliana* is particularly well suited for experimentally studying mutation as a tractable multicellular organism with a small genome, rapid generation time, a selfing mating system, and extensive mutant collections.

The traditional approach to measuring the spontaneous mutation rate is mutation accumulation lines,^7^ in which plants are propagated for multiple generations by single-progeny descent to minimize the effects of natural selection.^8^ These experiments have defined the germline mutation rate, spectrum, and distribution of mutation in the Arabidopsis Col-0 accession^9,10^ but take several years of maintenance of multiple independent lines to generate sufficient mutations to characterize processes or spectra. In contrast, duplex consensus sequencing uses the double-stranded nature of DNA and unique molecular identifiers to assign reads to their DNA fragment of origin, allowing for high-confidence mutation calls from individual DNA molecules and quantification of the somatic mutation rate.^11–13^ Duplex sequencing has recently been applied to Arabidopsis to characterize the distribution of somatic mutations in leaf tissue^14^ and define the mutational spectra of DNA repair knockouts,^15–17^ showing that leaf somatic mutation can be quantified and used to experimentally determine mutational signatures.

Measuring mutation within individuals makes it possible to compare tissues of the same organism, a question with particular significance in plants. In animals, somatic mutation rates are dramatically higher than germline rates and inversely correlated with lifespan, leading to the hypothesis that somatic mutation rates are shaped by natural selection.^18–20^ Plants do not have a strictly segregated germline,^21^ instead relying on a pool of undifferentiated stem cells in the meristem that switch from vegetative to reproductive production later in life, meaning somatic mutations can be germline relevant. There is evidence for genomic and developmental protection of the meristem,^22–24^ and reproductively relevant meristematic layers are estimated to have lower mutation rates in perennials.^25–28^ Within-plant comparisons using bulk whole-genome sequencing found higher mutation rates in petals than leaves, but bulk sequencing detects only clonally expanded mutations.^27^ Rare somatic mutations have not been compared between tissues of the same plant, limiting our understanding of the extent and mechanism of germline genome protection in plants. Similarly, while germline mutation accumulation per generation is insensitive to day length,^22^ how growth conditions alter the somatic mutation rate is largely unknown.

DNA damage and the repair processes that mitigate it produce mutations of characteristic types, shaping the mutation spectrum.^29,30^ Experimentally linking repair pathways to their signatures is critical for understanding the mutational biases of specific pathways and for exploring variation in natural populations.^31^ In Arabidopsis, the best defined mutational phenotypes come from mismatch repair (MMR).^17,32,33^ Loss of MSH2 (MutS homolog 2), which recognizes mismatches and small insertion-deletion loops, produces a germline spectrum dominated by C>T transitions and small deletions,^22,33^ making it a useful benchmark for comparing duplex-derived spectra.^16,17^ Because MMR is conserved across eukaryotes, *msh2* also offers a direct test of whether a repair pathway leaves the same mutational footprint across kingdoms.

Recent mutational phenotyping of DNA repair pathways has expanded our understanding of mutational signatures in plants,^15,17,32^ but many signatures beyond MMR remain undetermined. Nucleotide excision repair (NER) removes bulky lesions either through global or transcription-coupled recognition, while double-strand breaks trigger the DNA damage response (DDR), which coordinates their repair by homologous recombination or end joining. CSA1 (Cockayne Syndrome A-like) is the dominant CSA protein coupling nucleotide excision repair to transcription in Arabidopsis.^34^ Unlike in mammals, where CSA loss specifically disrupts transcription-coupled NER,^35^ Arabidopsis *csa1* mutants also fail to sustain induction of the global genome repair factor DDB2, suggesting a broader role in NER.^36^ ATM (Ataxia-Telangiectasia Mutated) is the kinase that signals double-strand breaks, phosphorylating the plant-specific transcription factor SOG1 to activate repair gene expression, cell-cycle arrest, and stem-cell death.^37,38^ MSH2, CSA1, and ATM each act at an early step of their respective pathways, making their knockouts a natural starting point for characterizing the genomic protection provided by MMR, NER, and DDR.

The Arabidopsis mutation rate increases in response to UV,^14,39^ heat,^40,41^ and salinity stress,^42,43^ likely due to the combinatorial effects of increased damage and less effective repair. The relationship between biotic stress and mutation rate is less clear. Immune signaling and the DNA damage response are closely linked,^44,45^ but whether immune-associated genome damage comes from the pathogen,^45–48^ programmed cell death,^49^ or immune signaling itself^44,48,49^ is unknown. Immune system activation signals through reactive oxygen species (ROS) and creates dramatic shifts in transcription, which have the potential to be mutagenic by exposing single-stranded DNA to the cellular environment. Constitutively active immune mutants are known to have high rates of phenotypic reversion, which could be explained by immune activation-induced genomic instability.^50–52^

Autoimmune lines provide the opportunity to isolate the effects of immune activation from pathogen presence, and because plants do not have a dedicated immune lineage, allow direct sequencing of cells in which immunity is constitutively active. These include the nucleotide-binding, leucine-rich repeat receptor (NLR) gain-of-function mutants *snc1-1*^53–55^ and *uni-1D*,^51,52^ the receptor-like protein (RLP) gain-of-function *snc2-1D*,^56^ and the cyclic nucleotide-gated channel mutant *dnd1*.^57^ While NLR-triggered cell death causes DNA damage detectable by comet assay,^49^ it is unknown whether genome instability is an intrinsic cost of immune activation outside of cell death related degradation. Measuring mutation in autoimmune lines can directly test whether immune signaling, independent of pathogens and cell death, alters the rate and spectrum of somatic mutations.

Here, we treat the *de novo* mutation rate and spectrum as a phenotype that can be measured within a single generation and ask how it is shaped by four factors: photoperiod, developmental fate, DNA repair capacity, and immune physiology. We adapted NanoSeq, a duplex consensus sequencing technique that achieves nanoscale error rates,^13^ to Arabidopsis leaf, root, pollen, and seed. We first established a wild-type baseline in leaves, finding that leaves of long day grown plants had a higher mutation rate and a distinct spectrum compared with short day grown plants. Comparing matched tissues from individual plants, we found that pollen carried the lowest SNV and indel burdens, which were not significantly different from per-generation germline estimates from mutation accumulation lines, suggesting that pollen can serve as a single-generation proxy for the germline mutation rate. In leaves of three DNA repair mutants, loss of MSH2 increased the SNV rate 55-fold and produced a spectrum closely resembling mismatch repair deficiency in yeast, human, and chicken cells, while loss of ATM and CSA1 produced smaller but significant increases of distinct character. Finally, three of four autoimmune mutants showed modest increases in the SNV rate, linking immune activation to genome instability. Together, these results establish mutational phenotyping as a tractable, single-generation readout of how development, genotype, environment, and physiology shape the genome’s exposure to mutation.

## Results

### Duplex sequencing measures the Arabidopsis somatic mutation rate and its sensitivity to photoperiod

To measure the somatic mutation rate, we adapted NanoSeq, a restriction-enzyme based duplex consensus sequencing method,^13^ to wild-type Arabidopsis leaves (**Fig. 1A**). Fragmenting DNA with a restriction enzyme serves two purposes: reducing the errors associated with sonication and decreasing the sequenceable genome space to improve efficiency of sequencing. Restriction enzyme HpyCH4V produces high and even nuclear genome coverage (**SFig. 1**),^13^ with fragments of sequenceable size covering 39.2% of the nuclear genome, which we refer to as the effective genome space.

**Figure 1:**
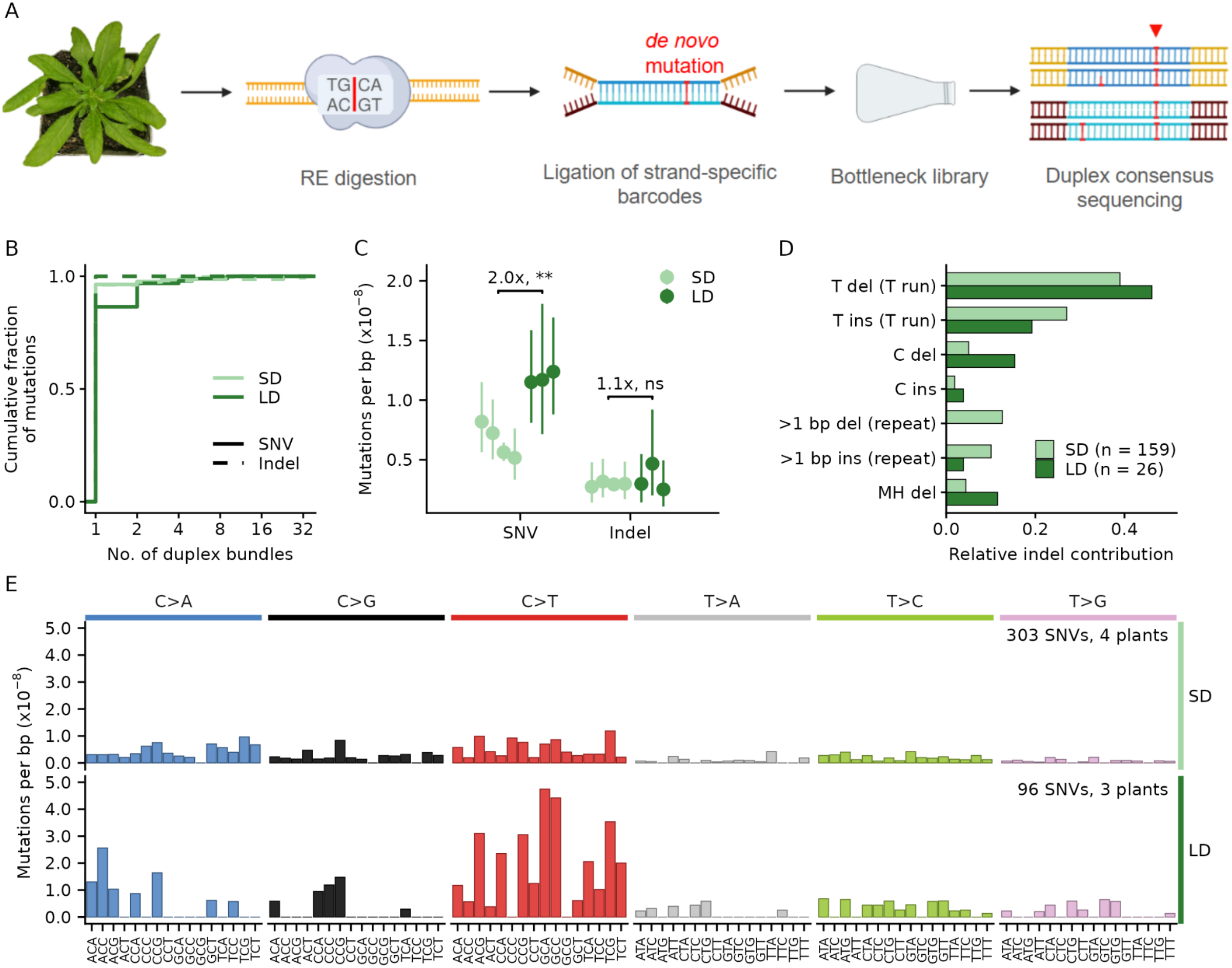
The somatic mutation rate and spectrum of Arabidopsis leaves. **A**. NanoSeq library preparation, adapted from Abascal *et al.* 2021. Restriction enzyme digestion replaces sonication, avoiding sonication-associated errors and reducing the effective genome space. Duplex consensus sequencing removes PCR and library preparation errors by assigning sequenced reads to their original DNA strand. **B.** Cumulative fraction of single nucleotide variant (SNVs) and insertions/deletions (indels) by the number of unique duplex bundles supporting each call. **C.** SNV and indel mutation rates (mutations per duplex-covered base pair) in leaves of LD and SD grown plants. Points are per-plant rates; bars are exact 95% Poisson confidence intervals. Labels give the LD/SD rate ratio and significance from a quasi-Poisson rate-ratio test (see Methods), Benjamini-Hochberg (BH) corrected across SNVs and indels. **D.** Indel mutation spectra and **E.** SNV mutation spectra of SD and LD grown plants, showing the mutation rate per type and context.

The efficiency of duplex sequencing is determined by the number of times each original molecule is sequenced (the duplicate rate) in relation to overall sequencing depth. This balance is set by the amount of library input into PCR and the depth of sequencing of the final library (**Fig. 1A**). We observed a saturating relationship between input to PCR and library complexity, with an empirically determined optimal duplicate rate of 82%, consistent with previous estimates^13^ (**SFig. 2A,B**). Libraries were sequenced to a median effective duplex coverage of 92.6× of the effective genome space (**SFig. 1B**). We called a mutation when reads from both the top and bottom strands of an original molecule (a duplex bundle) agreed (**Fig. 1A**). Most SNVs (94.0%) and indels (96.8%) were called by a single duplex bundle, indicating that we were primarily recovering very rare mutations present in one or a few cells (**Fig. 1B**). Despite high chloroplast and mitochondrial coverage (**SFig. 1A**), we recovered only a few organellar mutations, consistent with previously reported very low organellar mutation rates,^58^ and for the rest of the study we focused on the nuclear genome.

**Figure 2:**
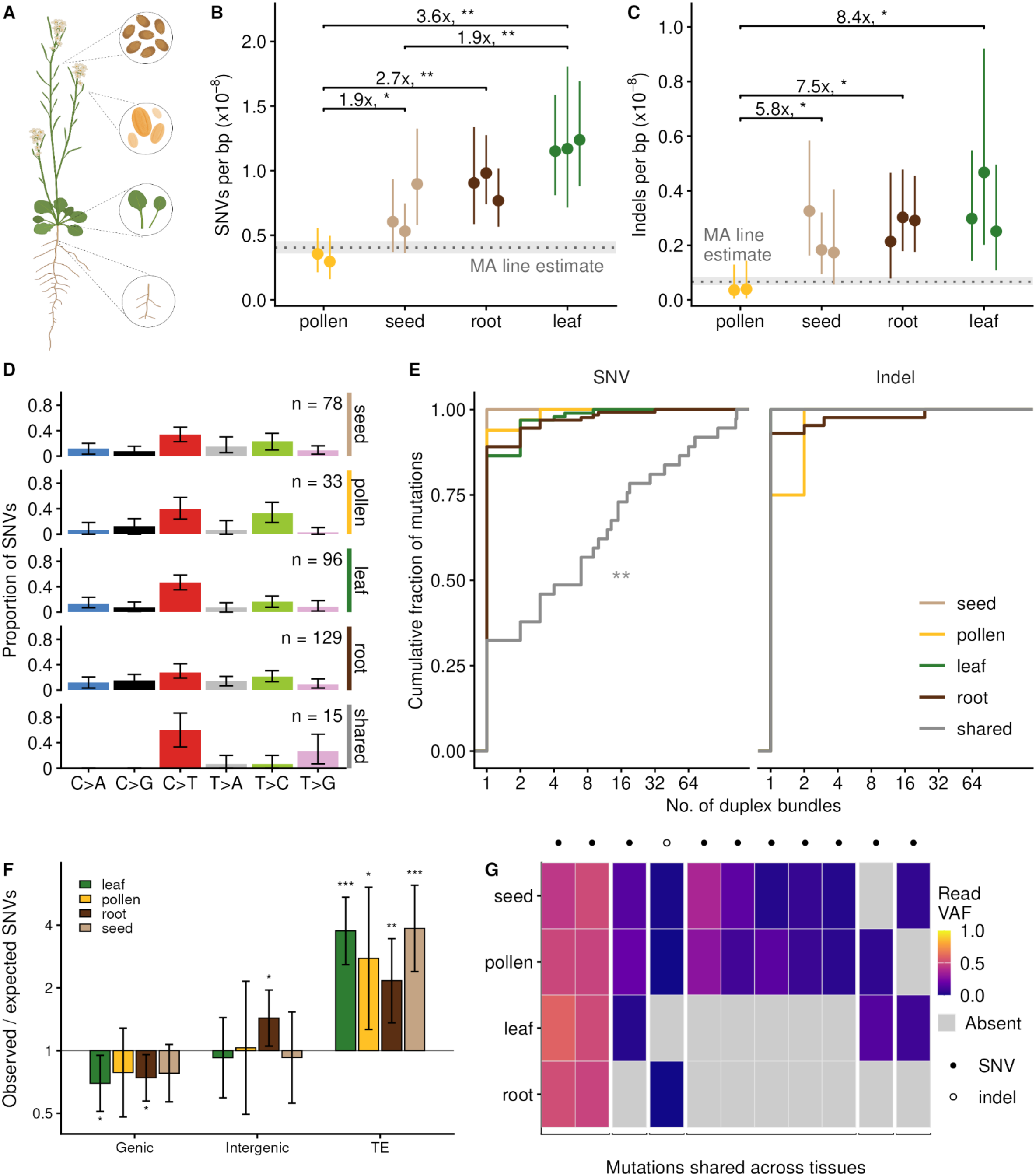
Pollen has lower mutation rates than somatic tissues. **A.** Collection of matched tissue from individual plants. **B.** SNV and **C.** indel rates per tissue. Points are per-library nuclear rates (mutations per duplex base pair) with 95% Poisson CIs. Significance shown is from a quasi-Poisson GLM, BH-adjusted. Mutation Accumulation (MA) rates were recalculated within the effective genome space.^9^ **D.** Proportion of SNVs of each substitution type per tissue and among mutations shared across tissues with bootstrap 95% CIs. **E.** Cumulative fraction of mutations by number of unique supporting duplex bundles for tissue-private and shared mutations. Significance shown is the result of a quasibinomial GLM of the per-plant fraction of mutations supported by >1 duplex bundle. **F.** Observed/expected SNVs in genic, intergenic, and TE regions; expected counts come from each library’s genome-wide trinucleotide-context rates and the region’s callable sequence. Bars show 95% CIs. Significance: quasi-Poisson test of observed/expected ≠ 1, BH-adjusted. **G.** Read-level VAF of shared SNVs and indels at sites with duplex coverage >5 in all four tissues.

We first compared rosette leaves of wild-type plants grown in short day (SD: 8h day, 16h night) and long day (LD: 16h day, 8h night) conditions to test if growth conditions change the mutation rate. LD leaves had a 2.0-fold higher SNV mutation rate than SD leaves (1.19 × 10^-8^ vs 0.59 × 10^-8^ per duplex bp; quasi-Poisson GLM, BH-adjusted p = 0.0059), while indel rates were similar (0.32 × 10^-8^ vs 0.29 × 10^-8^ ; p = 0.77) (**Fig. 1C**). Our LD estimate is lower than previous somatic SNV estimates in shoots (3.6 × 10^-8^),^14^ which may reflect differences in tissue sample, growth conditions, effective genome, or use of variant caller.

LD grown plants have a significantly different mutation spectrum from SD (**Fig. 1E**; Aggregate Mutation Spectrum Distance p = 0.029). The higher SNV rate in LD leaves was driven by C>T substitutions, which are 3.72× higher in LD (p = 0.018). C>T substitutions are characteristic of spontaneous cytosine deamination, and methylated cytosines increase the likelihood of deamination.^9,10^ The SD spectrum was relatively uniform, consistent with its low overall rate.

Somatic indels in both conditions were primarily thymine deletions and insertions at homopolymer sites (**Fig. 1D, SFig.1C**), a pattern attributed to replication slippage and observed in Arabidopsis mutation accumulation lines^9,10^ and in human tissues.^13,29^ Together, these results show that NanoSeq can measure somatic mutation as a phenotype in Arabidopsis and that photoperiod modulates both the rate and spectrum.

### Somatic and germline tissues show distinct mutation rates

To compare the mutation rate and spectrum across tissues, we grew plants in LD conditions to promote flowering and collected matched root, leaf, pollen, and seed tissue from three wild-type Arabidopsis plants (**Fig. 2A**). Pollen includes two haploid sperm cells and one non-transmitted, haploid vegetative nucleus separated from the sperm lineage by a single cell division, making pollen a close proxy for the paternal germline mutation burden. Seeds primarily include the diploid embryo, with minor contributions from the triploid endosperm and the maternally derived somatic seed coat. The pooled seed sample therefore integrates male and female germline mutations with additional somatic mutations arising during embryogenesis. The root and shoot lineages separate within the first few embryonic divisions, with rosette leaves recruited from the shoot apical meristem throughout vegetative growth.^59^

Pollen had the lowest SNV rate (3.3 × 10^-9^ mutations per bp), 1.9–3.6-fold below seed, root, and leaf (quasi-Poisson rate-ratio, BH-adjusted, p ≤ 0.023; **Fig. 2B**). Seed showed the highest variance between replicates but was significantly lower than leaf (1.9-fold lower, p = 0.0089). Pollen similarly had the lowest indel mutation rate (0.4 × 10^-9^ per bp), 5.8–8.4-fold below the other tissues (p ≤ 0.027); the other three tissues did not differ from one another (p ≥ 0.33; **Fig. 2C**). There was no significant difference in the type of indels between tissues, though we only recovered 4 pollen indels (**SFig 3B, C**). C>T was the most common substitution class in every tissue (28–47% of SNVs; **Fig. 2D, SFig. 3A**), and no substitution class differed significantly between any pair of tissues. We also observed similar relative burdens in each genomic compartment in all four tissues, with a depletion in genic regions and an enrichment in TEs (**Fig. 2F**).

**Figure 3:**
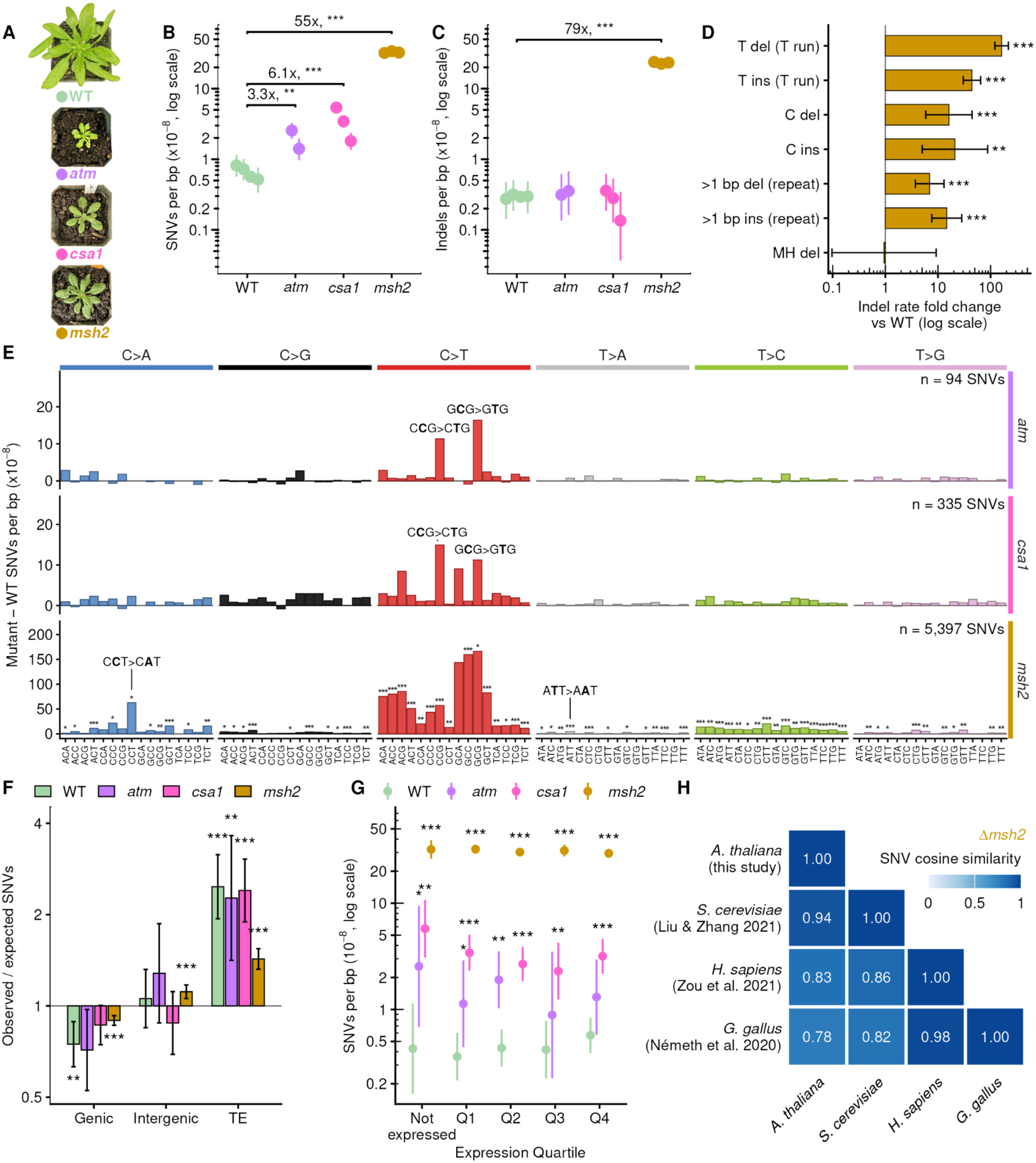
Mutational phenotypes of DNA repair disruption. **A.** Representative rosettes of wild type (WT; short day grown), *atm* (AT3G48190), *csa1* (AT1G27840), and *msh2* (AT3G18524). **B.** The SNV and **C.** indel rate across genotypes, with a log_10_ scale. Points are per-plant rates; bars are exact 95% Poisson confidence intervals. Significance shown is the result of pairwise quasi-Poisson rate-ratio test vs WT with BH correction. **D.** *msh2*/WT indel rate fold change, log scale. Error bars are 95% confidence intervals of the rate ratio and significance is the quasi-Poisson rate-ratio test, BH corrected. **E.** Mutant minus WT SNV rate per trinucleotide context and substitution type. Stars mark channels significantly enriched in the mutant (quasi-Poisson rate-ratio test per channel, BH corrected within genotype). **F.** Observed over expected SNVs in genic, intergenic, and TE regions. Error bars are 95% confidence intervals; Significance: quasi-Poisson test of observed/expected ≠ 1, BH-adjusted. **G.** SNV mutation rate (log_10_ scale) by expression quartile. Points are per-quartile rates, bars are 95% confidence intervals. Significance shown is mutant vs WT rate-ratio t-test with a BH correction. **H.** Cosine similarity of the delta SNV spectra of *msh2* homologs in yeast mutation accumulation lines,^60^ human iPSC cell lines,^61^ and chicken B-cell lines.^62^

To compare with published germline estimates, we re-estimated the mutation rate from a 25 generation mutation accumulation experiment^9^ within the effective genome space (4.0 × 10^-9^ SNVs and 0.7 × 10^-9^ indels per bp per haploid generation; Methods). Pollen was indistinguishable from this germline estimate (SNVs 0.81×, p = 0.37; indels 0.56×, p = 0.28). By contrast, seed, root, and leaf exceeded the germline estimate by 1.6- to 2.9-fold for SNVs (p ≤ 0.0069) and 3.3- to 4.7-fold for indels (p ≤ 1.4 × 10^-6^). Seed includes the endosperm and seed coat, and is therefore not exclusively representative of the germline, consistent with these relative differences to the mutation accumulation estimates.

To identify mutations shared between tissues, we re-called somatic SNVs and indel mutations without the variant allele frequency filter, while still ensuring that mutations were private to individual plants. This identified 16 mutations (15 SNVs and 1 indel) across three plants present in more than one tissue (**SFig. 3E**). Shared mutations had a higher proportion of C>T and a lower proportion of C>A than mutations found in individual tissues (**Fig. 2D**), though this comparison rests on a few mutations. Most SNVs found in one tissue were identified in one duplex bundle, but SNVs shared in multiple tissues had a median of 7 duplex bundles per tissue supporting the call (quasibinomial GLM; BH-corrected, p = 0.003) (**Fig. 2E**). The single shared indel was mostly supported by a single bundle per tissue. Both the high frequency and the presence across multiple tissues indicate that these shared SNVs occurred early in development and are shared by multiple cell lineages.

We then focused on the 11 shared mutations with duplex coverage > 5 in all four tissues from the same plant (**Fig. 2G**). Because most mutations are at very low frequency, failing to detect a mutation in a covered tissue does not rule out its presence, but these sites allow us to compare which tissues share mutations most often. Seed and pollen mutations are most often co-identified, consistent with a shared floral meristem lineage and self-fertilization (**Fig. 2G**). Root is underrepresented among the shared mutations, consistent with early developmental separation of the root and shoot meristems. Only two mutations were present in all four tissues and at a VAF near 0.5. These variants were not present in 10 sequenced sibling plants, indicating they are likely *de novo* germline mutations transmitted from the parental generation. Together, these results show lower SNV and indel rates in germline-relevant tissues, particularly pollen, and identify mutations of early meristematic origin shared across tissues.

### Disruption of DNA repair pathways shows distinct, conserved mutation phenotypes

To determine the change in mutation rate and spectrum due to disruption in DNA repair, we grew three lines with T-DNA insertions in DNA repair pathways and wild type (WT) in SD conditions to minimize the baseline mutational processes (**Fig 1C**). These plants were grown without explicit exogenous damage, so any increase in mutational burden indicates the gene is critical to maintaining genome stability from mostly endogenous DNA damage. We chose mutants in three separate pathways: *atm*, which is involved in double-strand break signaling,^37,63^ *csa1*, which is recruited to stalled RNA polymerases in the transcription-coupled repair pathway,^34,36^ and *msh2*, a known hypermutator line in the mismatch repair pathway involved in initial detection of the mismatch^22,33,64^ (**Fig 3A**). All three genotypes had a higher SNV mutation rate than WT (**Fig. 3B**), and only *msh2* had an increased indel rate (**Fig 3C**).

We observed an *atm* SNV rate 3.3× that of WT with C>T mutations accounting for 41% of the increase relative to WT and a *csa1* mutation rate 6.1× that of WT with C>T mutations accounting for 31% of the increase. No individual channel for either genotype was significantly different from WT after multiple hypothesis correction, but C>T in GCG and CCG had the largest difference in rates in both, indicating potential increase in deamination of methylated cytosines in the CG context (**Fig. 3E**). We report a 55× increase in the SNV mutation rate of *msh2* relative to WT, with a corresponding significant increase in mutations across 72 trinucleotide channels. The observed overall increase in C>T and T>C alongside CCT>CAT and ATT>AAT peaks is characteristic of MMR disruption (**SFig 4B**).^33,61,65^ The 79× increase in the indel mutation rate of *msh2* is characterized by increases across all indel categories except microhomology deletions, with the largest relative change in small T deletions (**Fig. 3D**). The majority of small T deletions are in homopolymer regions (**SFig 4A**). Both the ATT>AAT substitutions and the small T deletions in homopolymers are consistent with uncorrected polymerase slippage, where transient misalignment within a run produces a deletion and at the boundary produces a substitution.^66^

**Figure 4:**
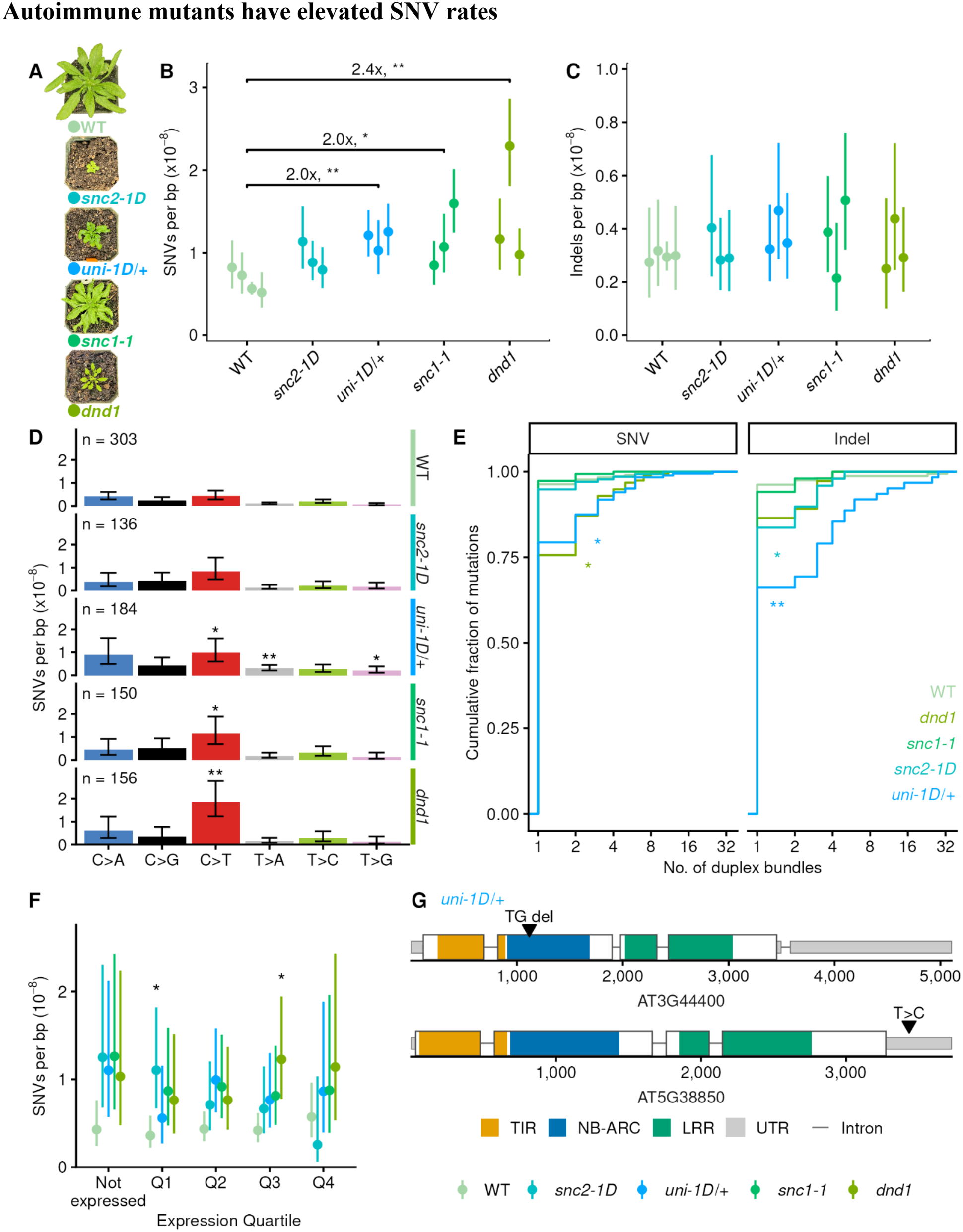
Mutational phenotypes of autoimmune mutants. **A.** Rosette pictures of WT (SD), *dnd1*, *snc1-1*, *snc2-1D*, and *uni-1D/+.* **B.** The SNV and **C.** Indel rate across genotypes. Points are per-plant rates; bars are 95% Poisson confidence intervals. Significance shown is the result of pairwise quasi-Poisson rate-ratio test; BH corrected. **D.** SNV mutation rate per mutation type.

It has been previously reported that MSH2 preferentially protects genes,^33^ and CSA1 is mechanistically tied to transcription,^34^ so we estimated the mutation rate in genic, intergenic, and TE regions relative to the neutral expectation based on trinucleotide composition (**Fig 3F**). Genic depletion was not significant in *atm* or *csa1*, but their genic observed/expected ratios also did not differ from WT. We did observe significant genic depletion in *msh2*, and its genic observed/expressed ratio did not differ significantly from WT (p = 0.20). Genic protection therefore persists in the absence of MSH2, although a partial contribution is possible.^33^ We then examined the mutation rate of genes expressed throughout shoot and leaf development. Both *csa1* and *msh2* had a significantly higher SNV mutation rate than WT across expression quartiles (p ≤ 0.0028), while *atm* was significantly higher in not expressed and lowly expressed (Q1 and Q2) genes (p ≤ 0.045; **Fig 3G**).

The *msh2* signature has been characterized in yeast mutation accumulation lines,^60^ human iPSC cell lines,^61^ and chicken B-cell lines,^62^ allowing for examination of conservation of signatures across kingdoms. We downloaded the mutation counts and normalized the spectra to the WT counts per species, removing baseline mutagenic processes and the genome composition of each organism (**SFig 4B**). We then used cosine similarity between the trinucleotide mutation spectra to measure their similarity.^30^ Disruption of MSH2 generates remarkably similar mutation spectra across species, with Arabidopsis most similar to yeast (cosine = 0.94) and human cell lines most similar to chicken cell lines (cosine = 0.98), potentially due to the higher oxidative damage reported in cell lines^61^ (**Fig 3H**). The *atm* mutational phenotype has also been characterized in human iPSC lines but did not show a distinct signature (**SFig. 4B**, cosine = 0.28). Together, these results characterize the mutational phenotype of disruption of three repair pathways, with strong conservation of *msh2* disruption across evolutionary distance.

### Autoimmune mutants have elevated SNV rates

Stars represent results of a per-type, quasi-Poisson rate ratio test, with BH correction within genotypes. **E.** Cumulative fraction of mutations called by number of unique duplex bundles. Significance shown is the result of a quasibinomial GLM of the per-plant fraction of mutations supported by >1 duplex bundle relative to WT, BH adjusted across mutation types. **F.** SNV mutation rate by expression quartile. Points are per-quartile rates, bars are 95% confidence intervals. Significance shown is mutant vs WT rate-ratio t-test with a BH correction. **G.** Gene models of two NLRs with mutations in the *uni-1D/+* background.

To see how activation of the immune system influences mutation rate, we quantified the mutational phenotypes of four autoimmune mutants. We chose mutants that had constitutive immune responses but no cell lesions to focus on changes in the mutational dynamics of living cells: *snc2-1D*, an autoactive receptor-like protein, *uni-1D/+*, a constitutively active nucleotide-binding leucine rich repeat receptor (NLR), *snc1-1*, a distinct autoactive NLR, and *dnd1*, a loss-of-function mutant of a cation channel (**Fig. 4A**). We observed slight but significant increases in the SNV rate for *uni-1D/+*, *snc1-1*, and *dnd1* (1.96–2.4×; p ≤ 0.011 quasi-Poisson GLM, BH correction), and a slight but not significant increase in *snc2-1D* (0.91 × 10^-8^, 1.52×, p = 0.074) (**Fig. 4B**). We observed high variation between biological replicates of *dnd1* and *snc1-1* SNV mutation rates (**Fig. 4B**). Both *dnd1* and *uni-1D/+* had a significantly higher fraction of SNV mutations called by >1 duplex bundle (quasibinomial GLM, BH corrected; p = 0.039) (**Fig. 4E**). Despite no significant difference in the indel rate (**Fig. 4C**), *uni-1D/+* and *snc2-1D* had a significantly higher fraction of indel mutations called by >1 duplex bundle (p ≤ 0.036) (**Fig. 4E**). This difference in duplex bundle fraction indicates a higher proportion of mutations shared between cells, either due to the altered development leading to dwarfism phenotypes (**Fig. 4A**) or disruption of mutational processes impacting more than one cell lineage.

Consistent with no difference in the overall mutation rate, *snc2-1D* did not show any significantly different mutation rates per type, while *dnd1*, *snc1-1*, and *uni-1D/+* had significantly higher C>T rates than WT, likely indicating an increase in spontaneous deamination of cytosines (**Fig. 4D**). In addition, *uni-1D/+* had a significantly higher T>A and T>G rate. Due to the immune-associated increase in ROS production, we hypothesized autoimmune lines would show an increase in C>A mutations, which is mostly commonly associated with oxidative damage. Surprisingly, we observed no such increase. No individual channel in the trinucleotide context were significantly higher than wild type (**SFig. 5C**).

We then used publicly available wild-type leaf expression data to estimate the mutation rate within expression quartiles (**Fig. 4F**). Despite no overall mutation enrichment, *snc2-1D* had a significantly higher mutation rate in lowly expressed genes (Q1). Similarly, *dnd1* had significantly higher rates in moderately expressed genes (Q3) (**Fig. 4F**), indicating possible transcription association in both genotypes (quasi-Poisson GLM per class, mutant vs WT Wald t, p ≤ 0.044). No autoimmune genotype had a significantly different genic, intergenic, or TE relative mutation rate from WT (**SFig. 5A**), showing consistent patterns of TE mutation enrichment and genic depletion.

It has been previously hypothesized that *uni-1D/+* has a high rate of phenotypic reversions due to somatic mutations in the UNI gene.^51^ Due to our use of restriction enzyme digestion and the distribution of cut sites, we recovered low coverage of the UNI gene (**SFig 5B**), but did observe mutations in two other NLRs in the *uni-1D/+* background (**Fig. 4G**): a frameshift mutation in the NB-ARC of the NLR AT3G44400 and a T>C mutation in the 3’UTR of the NLR AT5G38850. We did not observe NLR mutations in any other autoimmune genotypes (**STable 2**). These results together show a modest but significant increase in mutation rate associated with constitutive immune system activation.

## Discussion

Treating mutation as a phenotype, we found that developmental fate, photoperiod, DNA repair, and immune activation altered the rate or spectrum of new mutations, and that a few plants sequenced within a single generation were sufficient to detect these effects. Duplex sequencing therefore overcomes both the multi-year timescale and the limited mutation yield of mutation accumulation experiments, making the experimental study of mutation in plants scalable.

Leaves of plants grown in long-day conditions had a twofold higher SNV rate than those grown in short-day conditions, driven primarily by C>T substitutions. Long days increase daily light exposure and induce a suite of photoperiod-dependent developmental signaling pathways, either of which could alter DNA damage incidence or repair efficiency or fidelity. In contrast, per-generation germline mutation accumulation is reported to be insensitive to day length,^22^ suggesting that the somatic mutation rate may be more responsive to environmental conditions than the germline.

To test the difference between somatic and germline mutation rates explicitly, we compared mutation rates between tissues of the same plant. Leaf and root had the highest mutation rates and were not significantly different from each other, consistent with previous reports from bulk sequencing.^27^ Pollen had the lowest SNV and indel mutation rates, indicating genomic protection in germline tissues. This is consistent with recent reports of decreased mutation rates in reproductively relevant meristem layers.^25,26^ Pollen captures only the male germline but has mutation rates not significantly different from mutation accumulation estimates, meaning NanoSeq on pollen could serve as an accessible single-generation proxy for the germline mutation rate. The seed mutation excess relative to the mutation accumulation estimate could be due to mutations arising during embryo development, in the endosperm, and in the maternal seed coat that are not transmitted to the germline.

These results suggest protection of the germline genome in a short-lived annual selfing plant species, consistent with relaxed selection on mutation rates in terminal tissues where mutations carry no reproductive consequences. In humans and mice, somatic mutation rates per cell division are nearly two orders of magnitude higher than germline rates,^20^ whereas we observe a roughly threefold difference between leaf and the germline estimate, suggesting a tighter coupling of somatic and germline mutation in plants, likely due to the lack of a strictly segregated germline. Whether this protection is achieved through developmental protection of reproductively relevant meristematic layers from damage and division, through differential transcriptional programs of DNA repair after tissue differentiation, or a combination of the two is unknown, and would be informed by applying matched tissue duplex sequencing to species with a wide range of life histories.

Short day grown leaves have a low baseline mutation rate, making them a practical tissue for mutational phenotyping. We used leaves to phenotype three DNA repair knockouts and four autoimmune mutants. CSA1 is required for UV-B tolerance, working as the dominant protein in transcription-coupled nucleotide excision repair (TC-NER) in Arabidopsis.^34^ In addition, *csa1* mutants fail to sustain induction of the global genome repair factor DDB2 after UV-B treatment.^36^ Consistent with a role beyond transcription-coupled repair, *csa1* had increased spontaneous mutation without applied UV-B, and the increase was not restricted to expressed genes. We also observed a significant increase in SNV mutations in *atm* disruption. ATM signals double-strand breaks and activates the DNA damage response, including repair gene expression.^37,38^ Duplex sequencing does not capture double-strand breaks directly, and *atm* showed no increase in indels, which error-prone end joining would be expected to produce. The *atm* phenotype is therefore more likely to reflect downstream genomic stress or reduced induction of other repair pathways. Together, these results show that both CSA1 and ATM are required to maintain genomic integrity under non-stress conditions, and future work under UV or genotoxic stress would sharpen their mutational signatures.

In plants, MSH2 dimerizes with MSH6 or the plant-specific MSH7 to recognize single-base mismatches and with MSH3 to recognize insertion-deletion loops.^67^ Consistent with previous work,^16,17,33^ we observed an elevated mutation rate in *msh2* with characteristic MMR-deficient SNV and indel mutation spectra. We found that this signature is remarkably similar to MSH2-loss signatures in other kingdoms, indicating the deep evolutionary conservation of MMR. As more experimental signatures become available, comparative analyses will become a powerful tool for studying the evolution of DNA repair and mutation spectra between species.

Activation of the immune system in plants drastically changes the transcriptional landscape, and autoimmune plants show pronounced growth defects and developmental problems.^68^ It has been debated whether genomic instability is a feature of immune activation,^44,45,49^ and we have previously proposed that the genomic features of immune receptors may increase their likelihood of mutation.^69–71^ Three autoimmune mutants (*dnd1*, *snc1-1, and uni-1D/+*) showed modest but significant increases in the SNV mutation rate, indicating that immune system activation increases the genome-wide somatic mutation rate. Although this roughly twofold increase is smaller than those of DNA repair knockouts, it is comparable to our observed effect of photoperiod, and because immune activation is common in natural environments, it could contribute substantially to somatic mutation load. All three mutants accumulate elevated salicylic acid,^52,53,57^ which promotes ROS production as a part of immune signaling.^72^ We did not observe a strong oxidative damage C>A signal or a consistent transcription-associated increase in mutation. This indicates that the cause of the increase is not solely transcriptional stress or ROS, though we are limited by our use of wild-type expression data.^44,49,73^ The immune-associated disruption in development could contribute to a higher observed somatic mutation rate by altering the number of cell divisions or the meristem organization, but *snc2-1D*, the most extreme dwarf phenotype, did not have a significant increase in the SNV or indel mutation rate.

The *uni-1D/+* phenotype is unstable, with a reported high reversion frequency hypothesized to be due to SNVs in the UNI gene.^51^ While the UNI gene itself was not covered by our restriction enzyme fragmentation approach, we observed an overall increase in the SNV rate and mutations in two other NLRs. We hypothesize the reversion phenotype may reflect an overall increase in mutation, not specific hypermutator activity localized to the UNI coding sequence. We did not recover sufficient gene-level mutations to test if immune activation contributes to the diversity of NLRs specifically, though this effect is very likely subtle if present at all.^69^ Together, these results indicate that immune activation increases the SNV mutation rate and likely induces genomic instability, though the mechanism is not clear.

Measured as a phenotype, mutation reveals how plants balance genome stability across tissues. The germline genome is protected relative to somatic tissues, and immune activation and repair disruption carry a measurable mutational cost. Overlapping developmental and cellular protections keep the genome remarkably stable even in transient tissues of a short-lived annual plant.

## Materials and Methods

### Plant material and growth conditions

Plants were grown in Lambert High Porosity soil in Conviron CMP6050 or CMP6060 growth chambers under 120-150 μmol m^-2^s^-1^, 22 °C day 18 °C night, and ambient relative humidity (25-75%). *msh2* (SALK_002708), *csa1* (SALK_151258), *atm* (SALK_040423C), *snc2-1D* (CS69994), *dnd1* (CS6523) and *snc1-1* (CS69908) were ordered from the Arabidopsis Biological Resource Center. *uni-1D/+* introgressed into the Col-0 background was requested from Naoyuki Uchida at Nagoya University.^51,52^ All T-DNA mutant lines were genotyped by PCR, and all EMS mutant lines were genotyped by PCR and Sanger sequencing (**STable 3**). All lines were confirmed homozygous, except for *uni-1D/+*, which is a dominant gain-of-function allele and was confirmed heterozygous. All biological replicates were siblings descended from the same parent plant to allow for improved filtering of germline variants. For genotype comparisons, plants were grown in short day conditions (8h day, 16h night). For comparison of mutation rate between tissues, WT plants were grown in long day conditions (16h day, 8h night).

### Tissue collection

For genotype comparisons, rosette leaves were harvested at the first sign of floral bud development, 35-50 days after germination depending on the genotype, to control for differences in developmental speed (**STable 1**). Rosette leaves without signs of senescence were collected to a maximum of 1 g of wet weight tissue without destroying the rest of the plant, flash frozen in liquid nitrogen, and ground with a mortar and pestle before storing at −80 °C.

To collect pollen from individual plants, open inflorescences with emerging petals standing perpendicular to the floral axis (stage C)^74^ were collected and submerged in ice-cold 10% sucrose every few days after floral initiation. Samples were immediately frozen at −20 °C and collected until there were approximately 5 ml of floral tissue per plant. Pollen was purified as described previously.^75^ Briefly, frozen flowers were thawed on ice and combined per sample in a 50 ml Falcon tube with 15 ml sperm cell (SC) buffer (1.3 mM H_3_BO_3_, 3.6 mM CaCl_2_· 2H_2_O, 0.74 mM KH_2_PO_4_, 438 mM sucrose, 7 mM MOPS, 0.83 mM MgSO_4_· 7H_2_O, pH 6.0 stored at 4 °C). The flower-buffer solution was vortexed at 2500 rpm for 3 minutes, then poured through a single layer of Miracloth. The filtered solution was concentrated by several rounds of centrifugation, removing the majority of SC buffer and washing the walls of the tube. One milliliter was then transferred to a 1.5 ml tube and spun down at 500 × g for 2 min. The buffer was gently discarded, and several wash steps performed with SC buffer to remove non-pollen debris.

Finally, the pollen pellet was resuspended in 1 ml of SC buffer and strained through a 35 μm FACS cell strainer. Pollen was checked for purity by microscopy. The filtered solution was spun down (17,000 × g, 4 °C), the supernatant removed, and the pollen pellet stored at -20 °C.

Seeds were collected per plant and stored at 4 °C. 100 mg of seeds in a 1.5 ml tube were sterilized by incubating in 1ml of 50% bleach, 0.05% Tween-20 for 20 minutes, then rinsed seven times with ddH_2_O before drying on a speedvac. The tap root was isolated by washing the soil off the roots in distilled water, removing the root hairs and lateral roots, trimming the first 3 cm of growth, and flash freezing in liquid nitrogen in an Eppendorf tube.

### DNA Extraction

DNA was extracted from leaf tissue using the Qiagen DNAeasy Plant maxi (Qiagen 69104) and mini (Qiagen 68163) kits. Pollen DNA was extracted as described previously^76^ with slight modifications. 100μl of pollen grain pellets were resuspended in 4 volumes of lysis buffer (100 mM NaCl, 50 mM Tris-HCl pH 8, 1 mM EDTA, 1% SDS, with fresh β-mercaptoethanol to 5%). Proteinase K was added to a final concentration of 40 μg/ml, and the solution incubated overnight at 56 °C. The suspension was transferred to a new tube containing 100 μl of 0.5 mm zirconium beads and four 3 mm glass beads. The solution was vortexed at max speed for 90 seconds, centrifuged at max speed for 5 minutes, and the supernatant transferred to a new tube.

Then, 1/10 volume of ice-cold 5 M potassium acetate was added followed by 1 volume of chloroform:isoamyl alcohol to each tube, mixing by hand inversion. The solution was mixed on a rocking platform for 30 minutes, centrifuged, and the supernatant was transferred to a new tube before RNAse A was added to 100 μg/ml. The chloroform extraction step was repeated and the final supernatant was precipitated with ethanol.

Roots were cryoground in a bead beater for 1 min at 15,000 rpm with one 3 mm stainless steel bead. 500 μl of lysis buffer was added and vortexed briefly to mix. The lysis mixture was transferred to a new tube. RNAse A was added to 100 μg/ml, incubated for 30 min at 56 °C, and then proteinase K for 30 min at 56 °C. Then the samples were processed as described for the pollen samples, beginning with the addition of potassium acetate. Sterilized seeds were ground with a mortar and pestle with liquid nitrogen to a fine powder. Then, 500 μl of prewarmed CTAB buffer (100 mM Tris-HCl (pH 8.0), 1.4 M NaCl, 20 mM EDTA, 3% CTAB, and 0.2% β-mercaptoethanol) was added, and the solution was incubated at 65 °C for 30 minutes. Finally, two chloroform washes and an RNAse A treatment step were performed as described with pollen.

### NanoSeq Library Preparation and Sequencing

NanoSeq libraries were prepared as described previously^13^ with some minor modifications. High-quality genomic DNA samples were prepared at a total input of 50 ng in 20 µl nuclease-free water (NFW), with a minimum input of 5 ng where material was limiting. Restriction digestion with HpyCH4V was performed on-bead at 37 °C for 1 hour in a heat block as we found extended incubation improved digestion efficiency. Following digestion, a 1.5× AMPure bead cleanup was performed. A-tailing with 1 mM dATP/ddNTP and adapter ligation of xGen Duplex Seq Adapters (IDT 1080799) was performed as described. We then performed a two-sided AMPure bead cleanup to enrich for small fragments as large fragments decrease sequencing efficiency. First, 0.55× beads were added, pelleted, and the supernatant transferred to a new tube. A second 1× bead binding step was applied to this supernatant, followed by pelleting, two 75% ethanol washes, and elution in 50 µl NFW. Samples were stored at −20 °C.

The efficiency of NanoSeq libraries is determined by the bottleneck step, in which libraries are diluted before PCR to optimize the number of times an individual DNA molecule is sequenced. Libraries were quantified by a custom qPCR absolute quantification protocol. Quantification standards were prepared from a synthetic gBlock gene fragment (IDT, 479 bp, ∼38% GC content), flanked by xGen CS adapter sequences (IDT 1080799) in a six-point dilution series from 20 pM to 0.0002 pM in nuclease-free water (NFW) with 0.1% Tween-20. A serially diluted pre-amplification NanoSeq library from a previous run was used as a relative or single-point quantification standard when available. Each library was diluted into the assay’s active range (0.0002–20 pM) in NFW with 0.1% Tween-20 using sequential 1:10 dilutions; at least two independent dilution series were prepared per library where possible. qPCR reactions were assembled in 10 µl on a 384-well plate: 5 µl PowerUp SYBR Green Master Mix (2×, A25742), 1 µl of a 3 µM combined NanoqPCR primer stock (F: 5’-ACACTCTTTCCCTACACGAC-3’; R: 5’-GTGACTGGAGTTCAGACGTG-3’), and 4 µl template. Plates were sealed with a clear plastic cover and run on a QuantStudio 5 with the following program: UDG activation 50 °C 2 min; initial denaturation 95 °C 2 min; 40 cycles of 95 °C 15 sec / 60 °C 1 min with fluorescence acquisition; melt curve 60–95 °C. Absolute quantification was performed relative to the standard curve, with size-adjustment between the gBlock length (479 bp) and the mean library fragment length estimated by Fragment Analyzer.

A calibration curve of varying dilutions before the PCR step was generated to estimate efficiency relative to depth (**SFig. 2A,B**). Using this and the empirical efficiency of all sequenced libraries, we determined that 0.59 fmol input to PCR per billion read pairs sequenced yielded optimal efficiency for our libraries. Dilutions were prepared in 20 μl of NFW. 25 µl of NEBNext Ultra II Q5 Master mix and 5 µl of UDI-containing PCR primers were added to each dilution, and cycled 16 times before two consecutive 0.7× Ampure bead cleanups and a final elution in 50 µl. The final libraries were quantified by Qubit and library qPCR using the KAPA library quantification kit (KK4835) and supplied primers before pooling. Libraries were sequenced using NovaSeq X 25B 150 PE reads to an average of 486 M read pairs with 1% PhiX (**STable 1**).

### Somatic Mutation Calling and Filtering with DupCaller

Somatic SNVs and indels were called using DupCaller v1.2.12,^77^ implemented as a Snakemake workflow. Strand-specific unique dual indices were extracted from paired-end FASTQ files and appended to read headers using DupCaller trim. Tagged reads were aligned to the TAIR10 Arabidopsis thaliana reference genome (downloaded from Phytozome v13; Araport11 annotation) using bwa-mem v0.7.17.^78^ The *uni-1D/+* libraries were aligned and called on a modified reference carrying the Ws haplotype across the introgressed Chr1 interval. Optical duplicates were marked with GATK MarkDuplicates v4.6.2.0,^79^ preserving PCR duplicates for duplex consensus formation.

Somatic variants were called with a modified version of DupCaller call (v1.2.12 with three added options: *--mate-merge*, *--fragment-key*, and *--indel-context-trim*). These modifications merged both mates of each read pair into a single duplex family, keyed the duplex family by the barcode pair plus the unclipped 5’ end of the fragment, and removed indels whose context extended to the trimmed fragment end. Calling was restricted to the nuclear chromosomes with a maximum allele fraction of 0.35.^14^

Germline variants were excluded with a per-genotype germline VCF. Reads from all libraries of each plant were pooled and genotyped with GATK HaplotypeCaller, and sibling plants were jointly genotyped with CombineGVCFs and GenotypeGVCFs. Sites were hard-filtered (SNVs: QD < 2, FS > 60, MQ < 40, MQRankSum < −12.5, ReadPosRankSum < −8, SOR > 3; indels: QD < 2, FS > 200, ReadPosRankSum < −20, SOR > 10). Recurrent sequencing artifacts were masked with a panel-of-normals built from all 43 libraries (**STable 1**). Any position with ≥ 3 alternate reads making up ≥ 1% of reads at that position in more than two libraries was masked for SNVs and indels. After calling, any allele that passed all filters in two or more plants was treated as a likely artifact, and its position was masked in every library.

To find variants shared between tissues of one plant, calling was re-run with DupCaller’s *--rescue* option. Rescued variants were kept only if they were absent from the germline VCF and the panel-of-normals mask and private to an individual plant.

### Mutation Rate Estimates and Analysis

Duplex coverage was estimated per library using DupCaller estimate. Mutation rate was calculated as the number of unique mutated sites divided by duplex coverage. SNV mutation rates were calculated per trinucleotide context as the number of unique mutated sites divided by the number of duplex-covered positions at which that substitution could be detected. Mutation counts and duplex coverage were summed across biological replicates before dividing. Six class rates were computed in the same way after collapsing contexts by pyrimidine substitution type (ex: G>A recorded as its complement, C>T).

We used the Grubbs’ test on mutation burdens within each tissue group and genotype, and identified pollen sample KVKCS005A as an outlier (**STable 1**; Grubbs p=0.03 SNV and p=0.008 Indel). It was therefore excluded from burden estimates but kept for identification of shared mutations, as mutations supported by other tissues are unlikely to be artifacts.

Genic regions were defined as all Araport11 GTF gene features, transposable elements as all Araport11 transposable element features, and intergenic regions as the remainder of the TAIR10 nuclear genome using bedtools complement. For region-specific SNV and indel rates, unique PASS sites were counted within each region. The denominator was per-base duplex coverage from DupCaller call, summed over the region’s positions and excluding positions removed by the cross-plant recurrence mask.

To test whether the SNV rate in genomic compartments deviated from the expectation from their sequence composition, we compared observed SNV counts in each region with the number expected from each library’s genome-wide trinucleotide context mutation rates. The expected number of SNVs in a region was the sum of the context rate over 32 contexts multiplied by the region’s callable bases in that context. The observed number was the count of unique PASS SNV sites in the region.

We used a publicly available wild-type Col-0 RNA-seq tissue expression atlas to categorize genes by expression level.^80^ Genes with TPM < 1 were considered not expressed, and expressed genes TPM ≥ 1 were split into four quartiles by their mean TPM. We used 23 shoot tissues (seedling and adult leaf) for the leaf tissue, with ∼5,292 genes per expression quartile and 6,279 genes not expressed. For the other tissue-matched classes, we used adult root, flower stage 15 pollen, and embryo stages 6-10 with dry seed.

Rates were compared between categories with quasi-Poisson generalized linear models of per-plant unique-site counts (libraries from the same plant and tissue were treated as technical replicates and pooled), using log(duplex bases) as an offset. A single Pearson dispersion estimated from between-plant variation was floored at 1, so standard errors were never smaller than Poisson. Rate ratios were tested with a Wald t-test. When a group had zero mutations, the comparison used an exact Poisson rate test on pooled counts. For observed/expected analyses, expected counts (trinucleotide-composition based) replaced duplex bases as the offset. P-values were Benjamini-Hochberg adjusted within each panel’s set of comparisons. For each DNA repair mutant and autoimmune genotype, the SNV signature plotted was its “delta” spectrum: mutant rate minus wild-type rate in each channel. Channels enriched in a mutant were identified by a quasi-Poisson rate-ratio Wald test per channel with BH correction.

### Data Visualization

All figures were generated in R v4.4.0 within a Snakemake workflow. Mutation spectra (SBS6 and SBS96 trinucleotide contexts) and indel classes were derived from somatic variant calls with MutationalPatterns v3.14.0,^81^ using VariantAnnotation v1.50.0^82^ and the TAIR10 reference genome (BSgenome.Athaliana.TAIR.TAIR10 v1.0.0, Biostrings v2.72.1, Rsamtools v2.20.0). Genomic intervals and gene models were handled with GenomicRanges v1.56.2, IRanges v2.38.1, GenomicFeatures v1.56.0, txdbmaker v1.0.1 and rtracklayer v1.64.0.^83^ Differences between aggregate mutation spectra were tested with the aggregate mutation spectrum distance as implemented in mutspecdist v0.3.0.^84^

### Calculation of Mutation Accumulation Line Rate within the effective genome space

We re-analyzed whole-genome sequencing of 107 Col-0 mutation accumulation lines propagated for 25 generations.^9^ Reads were downloaded from SRA (fasterq-dump), aligned to TAIR10 with bwa-mem v0.7.17^78^ and duplicate-marked with GATK MarkDuplicates.^79^ Following Weng et al., each line was called with HaplotypeCaller in gVCF mode (diploid, nuclear chromosomes). The lines were then jointly genotyped with GenomicsDBImport and GenotypeGVCFs, emitting all sites. Variant sites were kept if more than half of the lines were genotyped (AN>107), and multiallelic sites were split. A variant was counted as a mutation if its alternate allele was homozygous in exactly one line with read depth ≥ 3. The effective genome space was the callable region of our NanoSeq library preparation, defined empirically by the sites with duplex coverage in at least half of the Col-0 leaf plants, excluding recurrently mutated sites. Mutations were only counted within these regions, and each line’s denominator was the number of sites with read depth ≥ 3 and QUAL ≥ 30. The per-generation rate was estimated by pooling lines in an intercept-only quasi-Poisson model (mutation count ∼ 1, offset log(callable bp x generations)), with 95% Wald confidence intervals scaled by the estimated dispersion.

Each tissue’s somatic rate was compared with this rate by a quasi-Poisson rate-ratio Wald test, using the tissue’s dispersion across replicates and the MA dispersion. P-values were Benjamini–Hochberg-adjusted across the four tissues, separately for SNVs and indels.

### Distribution of Supporting Duplex Bundles

To compare the distributions of the number of supporting duplex bundles between groups, we tested the fraction of mutations supported by more than one duplex bundle, with plants as replicates. For each mutation type, the number of mutations with >1 supporting bundle and the total number of mutations were summed per plant within each group. We fitted these per-plant counts with a quasibinomial GLM and estimated one Pearson dispersion parameter per panel, floored at 1. Contrasts were tested with a Wald t-test on the log odds ratio using the residual degrees of freedom. When a group’s pooled fraction was 0 or 1, the log odds ratio is undefined, and we used Fisher’s exact test on pooled counts instead. P values were Benjamini–Hochberg corrected for multiple hypothesis testing.

### Comparison of DNA repair mutant signatures

To compare the Arabidopsis *msh2* signature with MMR-deficiency signatures in other organisms, we rebuilt equivalent delta spectra (knockout rate with the baseline rate subtracted) from published knockout data. These were *S. cerevisiae msh2* MA lines,^60^ human iPSC MSH2 knockouts against the ATP2B4 knockout control line,^61^ and chicken DT40 MSH2⁻/⁻ clones.^62^ Rates were normalized per cell doubling or generation where the study reported durations, and per sample otherwise.

### Use of Generative AI

We used Claude Code Opus 5 to organize the Snakemake pipeline, manage GitHub documentation, and assist in the generation of plots and figure composites. Claude was also used for copy editing and error checking of the manuscript. We have reviewed all content and take full responsibility for the manuscript and code.

## Data Availability

Raw reads for this analysis were deposited to NCBI SRA BioProject PRJNA1153585. Intermediate data including filtered SNVs and indels per plant, trinucleotide coverage, and germline and panel of normals masks used to make the calls are available on Zenodo (10.5281/zenodo.24706200).

## Code Availability

The Snakemake pipeline for running DupCaller^77^ and all downstream processing and figure generation is available on GitHub (https://github.com/chandlersutherland/at-mutational-phenotypes.git).

## Acknowledgements

The authors are grateful to Yangnan Gu, Enrico Calvanese, Min Jia, Sheng Luan, Naoyuki Uchida, Chao Wang, Dan Sloan, and China Lunde for providing seeds, growth space, and plant growth support, and Yinwei Zeng, Ben Williams, Ian Henderson, and Matt Naish for providing protocols for DNA extraction from different tissues. The Berkeley Somatic Mutation Working Group provided a technical and intellectual community for mutation biology that helped with the execution of this work. The authors are grateful to Matt E. Weaver Jr. for critical reading of the manuscript. The plant graphics were created with <u>BioRender.com</u>. This research used QB3 Genomics Sequencing, (RRID:SCR_022170) and Savio computational cluster resource provided by the Berkeley Research Computing program at the University of California, Berkeley (supported by the UC Berkeley Chancellor, Vice Chancellor for Research, and Chief Information Officer). Chandler A Sutherland has been supported by the Grace Kase-Tsujimoto Graduate Fellowship. Ksenia V Krasileva is funded by NIH Director’s Award (1DP2AT011967-01) and the Innovative Genomics Institute.

## Author Contributions

**Chandler A. Sutherland**: Conceptualization; data curation; formal analysis; validation; visualization; methodology; writing - original draft. **Ksenia V. Krasileva**: Conceptualization; resources; funding acquisition; supervision; project administration; writing - review and editing.

---

**Supplementary Figure 1:**
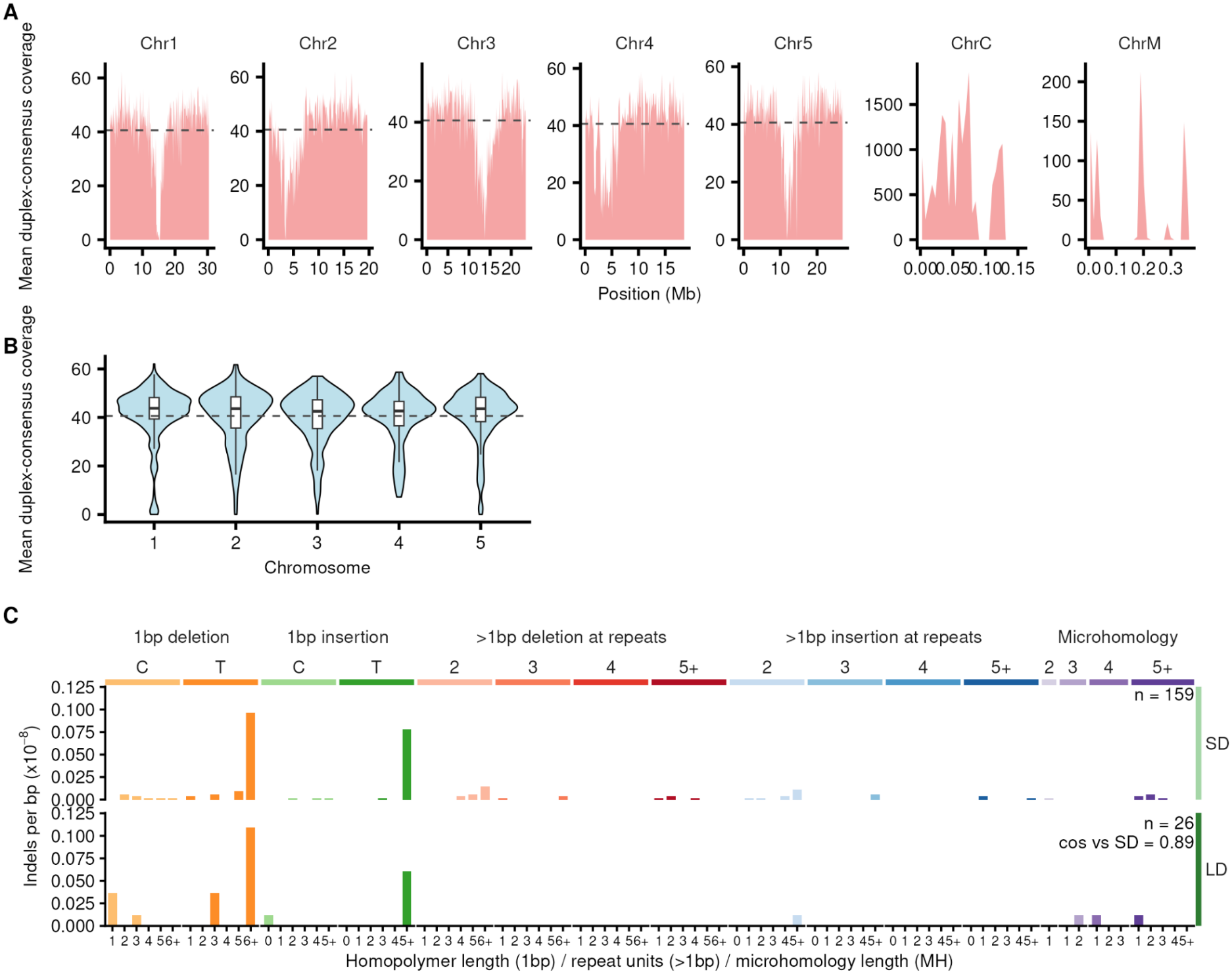
Genome coverage of HpyCH4V NanoSeq libraries; ID83 indel spectra of WT. **A.** Duplex consensus genome coverage of HpyCH4V from a representative sample. **B.** Mean effective nuclear duplex coverage in a representative sample. **C.** Indel 83 channel spectra for LD and SD grown leaves. Mutation rate is grouped by size and inserted/deleted base.

**Supplementary Figure 2:**
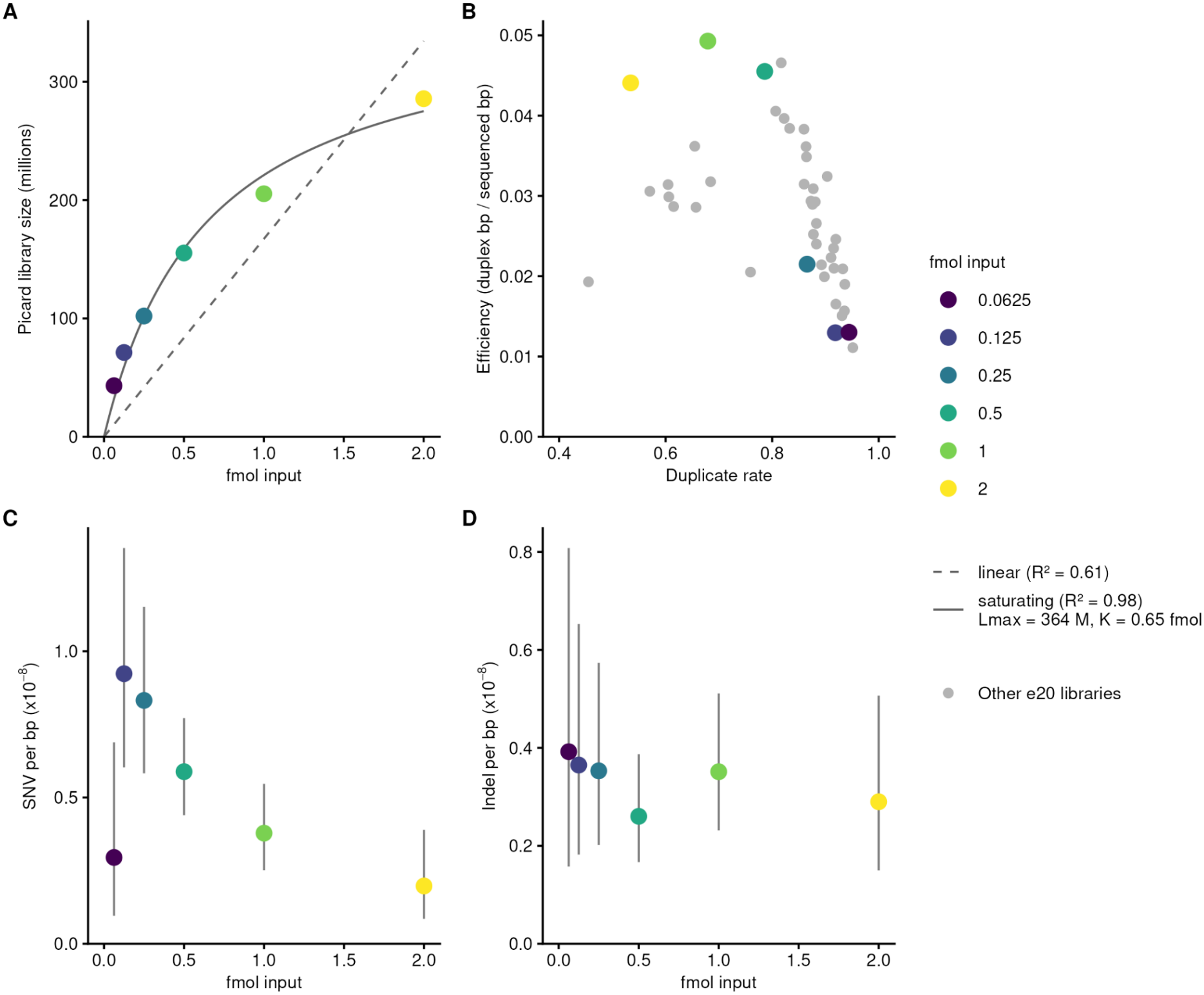
Empirical determination of optimal fmol input for PCR. **A.** Picard estimated library size vs fmol input. At this sequencing depth, we are sequencing nearly all molecules in the lower inputs, creating a saturating curve. **B.** Duplicate rate, the fraction of read pairs that are copies of the same original DNA fragment, vs efficiency for all sequenced libraries, with the calibration curve highlighted. **C.** The SNV and **D.** Indel burden estimates across the calibration curve.

**Supplementary Figure 3:**
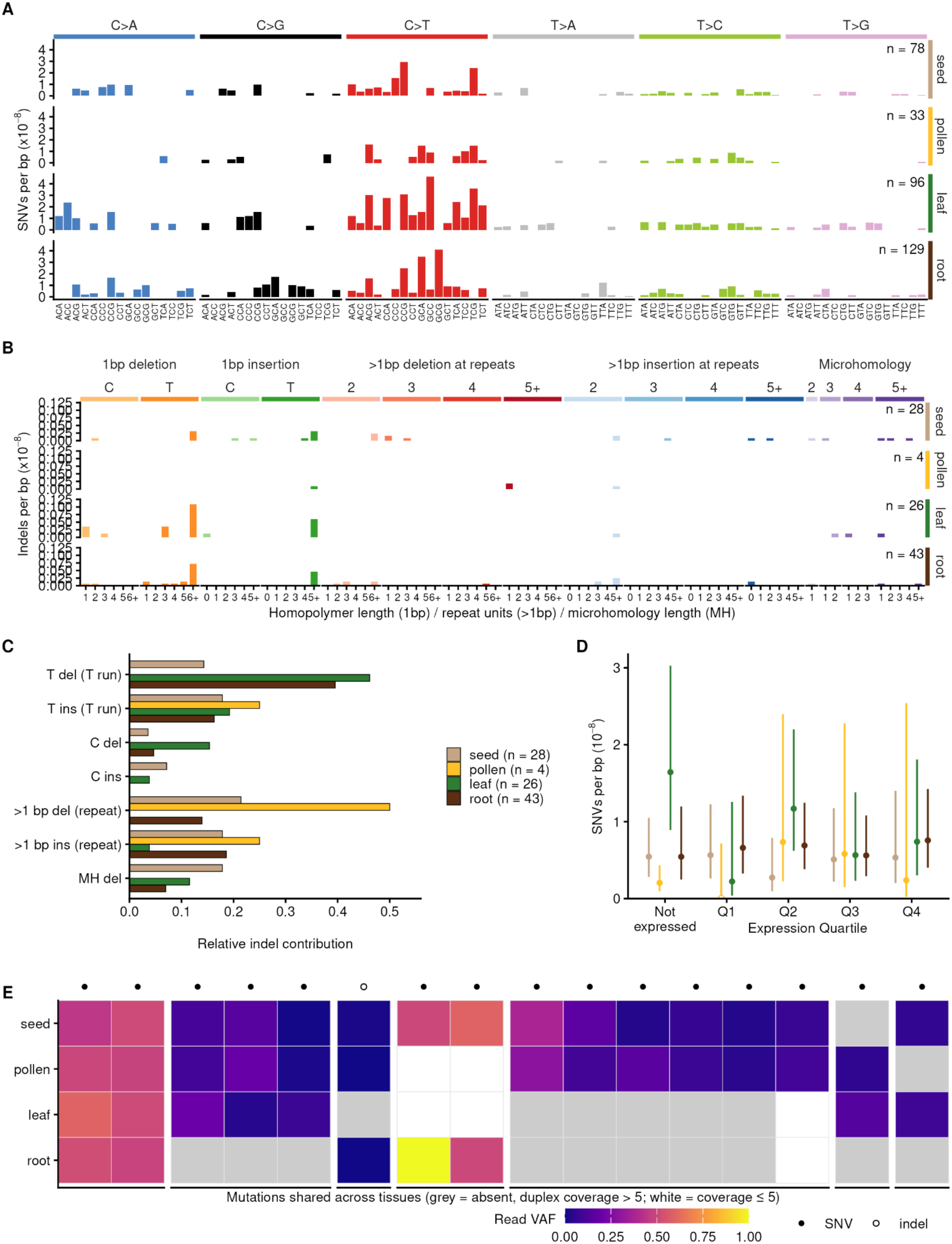
Mutation spectra of individual tissues. **A.** SNV mutation spectra in the 96 trinucleotide context. **B.** Indel mutation spectra of each tissue. **C.** Relative indel contribution per indel type across tissues. **D.** SNV mutation rate (log_10_ scale) by expression quartile. Points are per-quartile rates, bars are 95% confidence intervals. **E.** All shared mutations, including those without coverage in all four tissues.

**Supplementary Figure 4:**
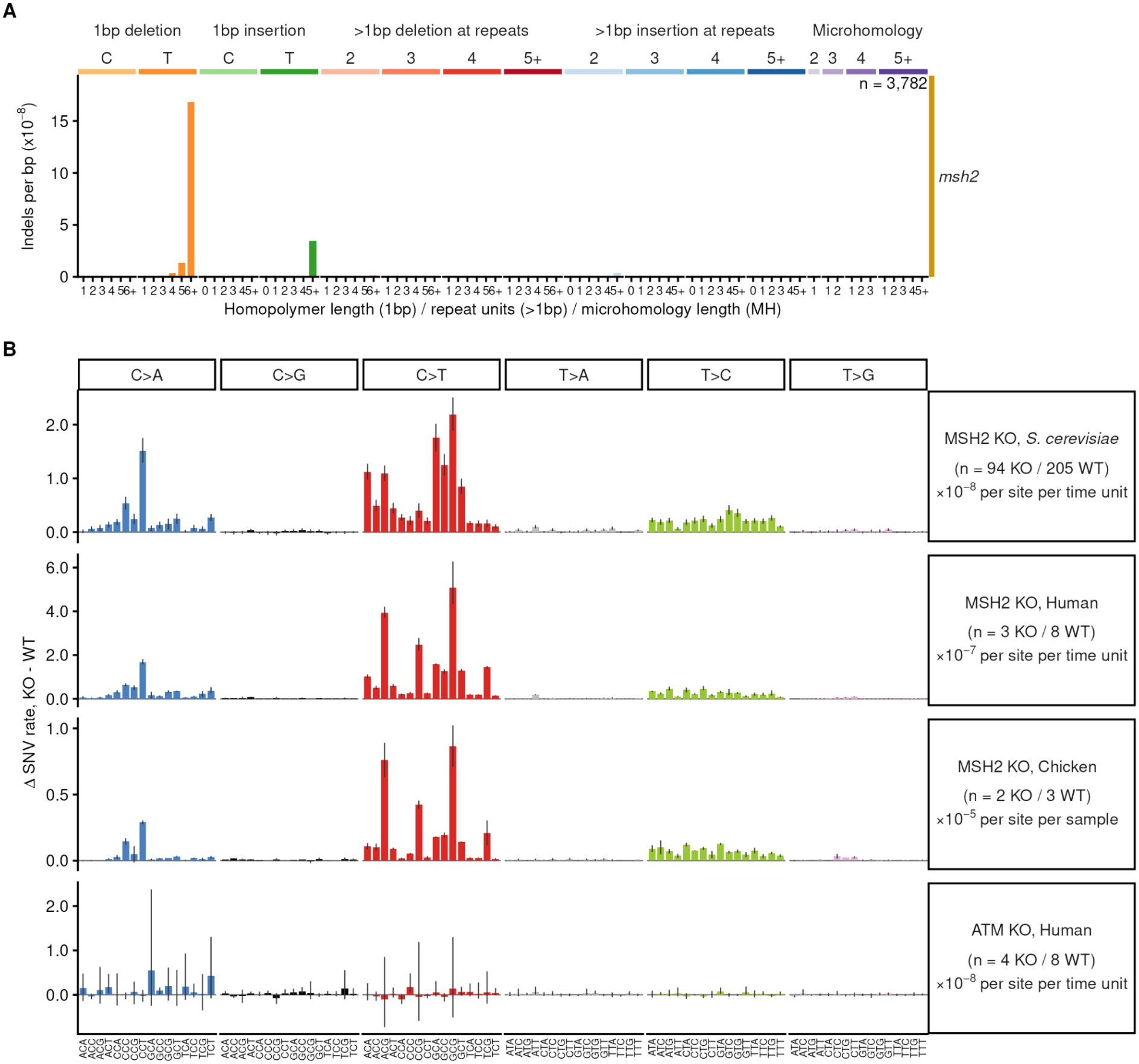
Extended mutational phenotype of DNA repair disruption. **A.** Indel 83 channel spectra for *msh2*. Mutation rate is grouped by size and inserted/deleted base. **B**. *msh2* signatures normalized by WT and genome composition from yeast mutation accumulation lines, human iPSC cell lines, and chicken cell lines; *atm* signature from human iPSC cell lines.

**Supplementary Figure 5:**
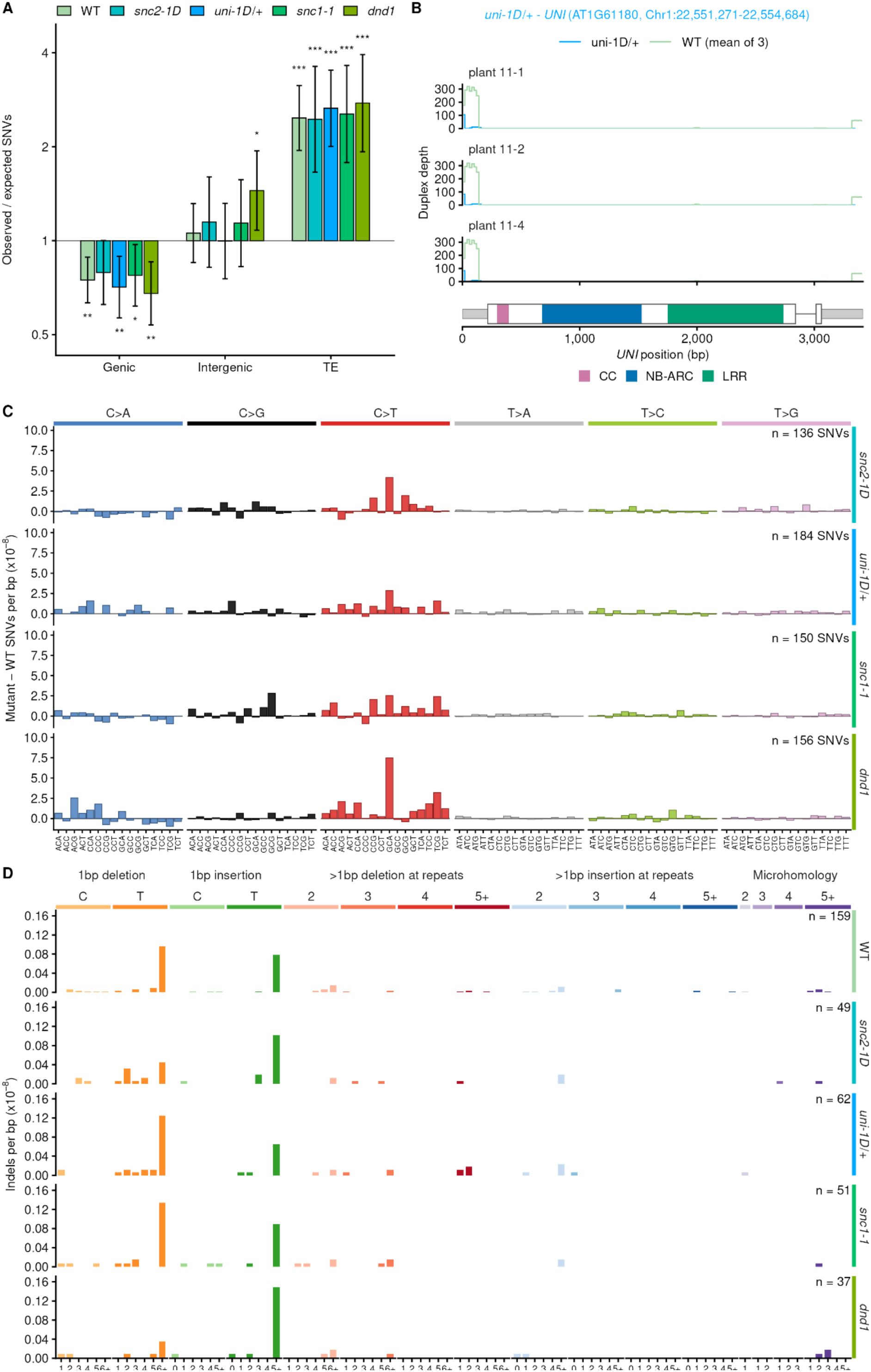
Extended mutational phenotype of autoimmune mutants. **A.** Observed over expected SNVs in genic, intergenic, and TE regions. **B.** Coverage of the UNI gene in *uni-1D/+* mutants, mapped to both the Ws and Col-0 (WT) backgrounds in this region because *uni-1D/+* is heterozygous **C.** SBS96 and **D.** ID83 mutation spectra for autoimmune mutants.

## References

1. Lynch, M. et al. The divergence of mutation rates and spectra across the Tree of Life. EMBO Rep. 24, e57561 (2023).

2. Beichman, A. C. et al. Evolution of the Mutation Spectrum Across a Mammalian Phylogeny. Mol. Biol. Evol. 40, msad213 (2023).

3. Harris, K. & Pritchard, J. K. Rapid evolution of the human mutation spectrum. eLife 6, e24284 (2017).

4. Pham, M. H. et al. A comprehensive atlas of somatic mutation rates and mutational signatures in normal human cells. 2026.08.28.747772 Preprint at 10.64898/2026.08.28.747772 (2026).

5. Monroe, J. G. et al. Mutation bias reflects natural selection in Arabidopsis thaliana. Nature 602, 101–105 (2022).

6. Goldberg, M. E. & Harris, K. Mutational Signatures of Replication Timing and Epigenetic Modification Persist through the Global Divergence of Mutation Spectra across the Great Ape Phylogeny. Genome Biol. Evol. 14, evab104 (2022).

7. Mukai, T. The Genetic Structure of Natural Populations of Drosophila melanogaster. I. Spontaneous mutation rate of polygenes controlling viability. Genetics 50, 1–19 (1964).

8. Shaw, R. G., Byers, D. L. & Darmo, E. Spontaneous mutational effects on reproductive traits of Arabidopsis thaliana. Genetics 155, 369–378 (2000).

9. Weng, M.-L. et al. Fine-Grained Analysis of Spontaneous Mutation Spectrum and Frequency in Arabidopsis thaliana. Genetics 211, 703–714 (2019).

10. Ossowski, S. et al. The Rate and Molecular Spectrum of Spontaneous Mutations in Arabidopsis thaliana. Science 327, 92–94 (2010).

11. Kennedy, S. R. et al. Detecting ultralow-frequency mutations by Duplex Sequencing. Nat. Protoc. 9, 2586–2606 (2014).

12. Schmitt, M. W. et al. Detection of ultra-rare mutations by next-generation sequencing. Proc. Natl. Acad. Sci. 109, 14508–14513 (2012).

13. Abascal, F. et al. Somatic mutation landscapes at single-molecule resolution. Nature 593, 405–410 (2021).

14. Meyer, C. A., Nelms, B. & Schmitz, R. J. Nanorate sequencing reveals the Arabidopsis somatic mutation landscape. Proc. Natl. Acad. Sci. 122, e2514194122 (2025).

15. Waneka, G., et al. Disruption of recombination machinery alters the mutational landscape in plant organellar genomes. G3 15, jkaf029 (2025).

16. Waneka, G., Pate, B., Monroe, J. G. & Sloan, D. B. Exploring the Relationship Between Gene Expression and Low-Frequency Somatic Mutations in Arabidopsis with Duplex Sequencing. Genome Biol. Evol. 16, evae213 (2024).

17. Meyer, C. A. & Schmitz, R. J. Mutational consequences of perturbing DNA repair and chromatin state in Arabidopsis. Preprint at 10.64898/2026.08.04.742834 (2026).

18. Beichman, A. C., Zhu, L. & Harris, K. The Evolutionary Interplay of Somatic and Germline Mutation Rates. Annu. Rev. Biomed. Data Sci. 7, 83–105 (2024).

19. Cagan, A. et al. Somatic mutation rates scale with lifespan across mammals. Nature 604, 517–524 (2022).

20. Milholland, B. et al. Differences between germline and somatic mutation rates in humans and mice. Nat. Commun. 8, 15183 (2017).

21. Lanfear, R. Do plants have a segregated germline? PLoS Biol. 16, e2005439 (2018).

22. Watson, J. M. et al. Germline replications and somatic mutation accumulation are independent of vegetative life span in Arabidopsis. Proc. Natl. Acad. Sci. 113, 12226–12231 (2016).

23. Dai, D., Chen, K., Tao, J. & Williams, B. P. Aging drives a program of DNA methylation decay in plant organs. Science 391, eadu2392 (2026).

24. Burian, A., Barbier de Reuille, P. & Kuhlemeier, C. Patterns of Stem Cell Divisions Contribute to Plant Longevity. Curr. Biol. 26, 1385–1394 (2016).

25. Amundson, K. R., et al. Spatial variation in the mutation rate within the plant shoot apical meristem. Proc. Natl. Acad. Sci. 122, e2514507122 (2025).

26. Goel, M. et al. The vast majority of somatic mutations in plants are layer-specific. Genome Biol. 25, 194 (2024).

27. Wang, L. et al. The architecture of intra-organism mutation rate variation in plants. PLOS Biol. 17, e3000191 (2019).

28. Davis, M. W. et al. Genome degradation in plant tissue culture. Proc. Natl. Acad. Sci. 123, e2530182123 (2026).

29. Alexandrov, L. B. et al. The repertoire of mutational signatures in human cancer. Nature 578, 94–101 (2020).

30. Alexandrov, L. B. et al. Signatures of mutational processes in human cancer. Nature 500, 415–421 (2013).

31. Zou, X. et al. Validating the concept of mutational signatures with isogenic cell models. Nat. Commun. 9, 1744 (2018).

32. Quiroz, D. et al. H3K4me1 recruits DNA repair proteins in plants. Plant Cell 36, 2410–2426 (2024).

33. Belfield, E. J. et al. DNA mismatch repair preferentially protects genes from mutation. Genome Res. 28, 66–74 (2018).

34. Kaya, S., Adebali, O., Oztas, O. & Sancar, A. Genome-wide Excision Repair Map of Cyclobutane Pyrimidine Dimers in Arabidopsis and the Roles of CSA1 and CSA2 Proteins in Transcription-coupled Repair. Photochem. Photobiol. 98, 707–712 (2022).

35. van der Horst, B. et al. UVB radiation-induced cancer predisposition in Cockayne syndrome group A (Csa) mutant mice. DNA Repair 1, 143–157 (2002).

36. Biedermann, S. & Hellmann, H. The DDB1a interacting proteins ATCSA-1 and DDB2 are critical factors for UV-B tolerance and genomic integrity in Arabidopsis thaliana. Plant J. 62, 404–415 (2010).

37. Garcia, V. et al. AtATM is essential for meiosis and the somatic response to DNA damage in plants. Plant Cell 15, 119–132 (2003).

38. Yoshiyama, K. O. et al. ATM-mediated phosphorylation of SOG1 is essential for the DNA damage response in Arabidopsis. EMBO Rep. 14, 15 (2013).

39. Willing, E.-M. et al. UVR2 ensures transgenerational genome stability under simulated natural UV-B in Arabidopsis thaliana. Nat. Commun. 7, 13522 (2016).

40. Lu, Z. et al. Genome-wide DNA mutations in Arabidopsis plants after multigenerational exposure to high temperatures. Genome Biol. 22, 160 (2021).

41. Belfield, E. J. et al. Thermal stress accelerates Arabidopsis thaliana mutation rate. Genome Res. 31, 40–50 (2021).

42. Jiang, C. et al. Environmentally responsive genome-wide accumulation of de novo Arabidopsis thaliana mutations and epimutations. Genome Res. 24, 1821–1829 (2014).

43. Chirinos-Arias, M. C. & Spampinato, C. P. Spontaneous and salt stress-induced molecular instability in the progeny of MSH7 deficient *Arabidopsis thaliana* plants. DNA Repair 145, 103801 (2025).

44. Yan, S. et al. Salicylic Acid Activates DNA Damage Responses to Potentiate Plant Immunity. Mol. Cell 52, 602–610 (2013).

45. Song, J. & Bent, A. F. Microbial Pathogens Trigger Host DNA Double-Strand Breaks Whose Abundance Is Reduced by Plant Defense Responses. PLOS Pathog. 10, e1004030 (2014).

46. Shah, J. M., C, A. & Nair, P. S. Plant Growth Promoting Rhizobacteria (PGPRs) Alter Plant Host Somatic Mutation Frequencies. Int. J. PLANT Environ. 5, 149–154 (2019).

47. Shah, J. M. et al. Suppression of different classes of somatic mutations in Arabidopsis by vir gene-expressing Agrobacterium strains. BMC Plant Biol. 15, 210 (2015).

48. Lucht, J. M. et al. Pathogen stress increases somatic recombination frequency in Arabidopsis. Nat. Genet. 30, 311–314 (2002).

49. Rodriguez, E. et al. DNA damage as a consequence of NLR activation. PLoS Genet. 14, e1007235 (2018).

50. Yi, H. & Richards, E. J. Gene Duplication and Hypermutation of the Pathogen Resistance Gene SNC1 in the Arabidopsis bal Variant. Genetics 183, 1227–1234 (2009).

51. Ogawa, T., et al. Efficient In Planta Detection and Dissection of De Novo Mutation Events in the Arabidopsis thaliana Disease Resistance Gene UNI. Plant Cell Physiol. 57, 1123–1132 (2016).

52. Igari, K. et al. Constitutive activation of a CC-NB-LRR protein alters morphogenesis through the cytokinin pathway in Arabidopsis. *Plant J*. Cell Mol. Biol. 55, 14–27 (2008).

53. Li, X., Clarke, J. D., Zhang, Y. & Dong, X. Activation of an EDS1-mediated R-gene pathway in the snc1 mutant leads to constitutive, NPR1-independent pathogen resistance. Mol. Plant. Microbe Interact. 14, 1131–1139 (2001).

54. Zhu, Z. et al. Arabidopsis resistance protein SNC1 activates immune responses through association with a transcriptional corepressor. Proc. Natl. Acad. Sci. 107, 13960–13965 (2010).

55. Zhang, Y., Goritschnig, S., Dong, X. & Li, X. A gain-of-function mutation in a plant disease resistance gene leads to constitutive activation of downstream signal transduction pathways in suppressor of npr1-1, constitutive 1. Plant Cell 15, 2636–2646 (2003).

56. Zhang, Y. et al. Arabidopsis snc2-1D Activates Receptor-Like Protein-Mediated Immunity Transduced through WRKY70. Plant Cell 22, 3153–3163 (2010).

57. Clough, S. J. et al. The Arabidopsis dnd1 “defense, no death” gene encodes a mutated cyclic nucleotide-gated ion channel. Proc. Natl. Acad. Sci. 97, 9323–9328 (2000).

58. Zwonitzer, K. D. et al. Genome copy number predicts extreme evolutionary rate variation in plant mitochondrial DNA. Proc. Natl. Acad. Sci. 121, e2317240121 (2024).

59. Scheres, B. et al. Embryonic origin of the Arabidopsis primary root and root meristem initials. Development 120, 2475–2487 (1994).

60. Liu, H. & Zhang, J. The rate and molecular spectrum of mutation are selectively maintained in yeast. Nat. Commun. 12, 4044 (2021).

61. Zou, X. et al. A systematic CRISPR screen defines mutational mechanisms underpinning signatures caused by replication errors and endogenous DNA damage. *Nat*. Cancer 2, 643–657 (2021).

62. Németh, E. et al. Two main mutational processes operate in the absence of DNA mismatch repair. DNA Repair 89, 102827 (2020).

63. Amiard, S., Depeiges, A., Allain, E., White, C. I. & Gallego, M. E. Arabidopsis ATM and ATR Kinases Prevent Propagation of Genome Damage Caused by Telomere Dysfunction[W]. Plant Cell 23, 4254–4265 (2011).

64. Leonard, J. M., Bollmann, S. R. & Hays, J. B. Reduction of stability of arabidopsis genomic and transgenic DNA-repeat sequences (microsatellites) by inactivation of AtMSH2 mismatch-repair function. Plant Physiol. 133, 328–338 (2003).

65. Meier, B. et al. Mutational signatures of DNA mismatch repair deficiency in C. elegans and human cancers. Genome Res. 28, 666–675 (2018).

66. Kunkel, T. A. & Bebenek, K. DNA replication fidelity. Annu. Rev. Biochem. 69, 497–529 (2000).

67. Culligan, K. M. & Hays, J. B. Arabidopsis MutS homologs-AtMSH2, AtMSH3, AtMSH6, and a novel AtMSH7-form three distinct protein heterodimers with different specificities for mismatched DNA. Plant Cell 12, 991–1002 (2000).

68. Freh, M., Gao, J., Petersen, M. & Panstruga, R. Plant autoimmunity-fresh insights into an old phenomenon. Plant Physiol 188, 1419–1434 (2022).

69. Sutherland, C. A., Prigozhin, D. M., Monroe, J. G. & Krasileva, K. V. High allelic diversity in Arabidopsis NLRs is associated with distinct genomic features. EMBO Rep. 1–17 (2024) doi:10.1038/s44319-024-00122-9.

70. Sutherland, C. A., Stevens, D. M., Seong, K., Wei, W. & Krasileva, K. V. The resistance awakens: Diversity at the DNA, RNA, and protein levels informs engineering of plant immune receptors from Arabidopsis to crops. Plant Cell 37, koaf109 (2025).

71. Prigozhin, D. M., Sutherland, C. A., Rangavajjhala, S. & Krasileva, K. V. Majority of the highly variable NLRs in maize share genomic location and contain additional target-binding domains. Mol. Plant-Microbe Interactions® 38, 275–284 (2024).

72. Xu, E. & Brosché, M. Salicylic acid signaling inhibits apoplastic reactive oxygen species signaling. BMC Plant Biol. 14, 155 (2014).

73. Camborde, L., Raynaud, C., Dumas, B. & Gaulin, E. DNA-Damaging Effectors: New Players in the Effector Arena. Trends Plant Sci. 24, 1094–1101 (2019).

74. Alexander, L. E., Gilbertson, J. S., Xie, B., Song, Z. & Nikolau, B. J. High spatial resolution imaging of the dynamics of cuticular lipid deposition during Arabidopsis flower development. Plant Direct 5, e00322 (2021).

75. Santos, M. R., Bispo, C. & Becker, J. D. Isolation of Arabidopsis Pollen, Sperm Cells, and Vegetative Nuclei by Fluorescence-Activated Cell Sorting (FACS). in Plant Germline Development (ed. Schmidt, A.) vol. 1669 193–210 (Springer New York, New York, NY, 2017).

76. Choi, K., Yelina, N. E., Serra, H. & Henderson, I. R. Quantification and Sequencing of Crossover Recombinant Molecules from Arabidopsis Pollen DNA. in Haplotyping: Methods and Protocols (eds Tiemann-Boege, I. & Betancourt, A.) 23–57 (Springer, New York, NY, 2017). doi:10.1007/978-1-4939-6750-6_2.

77. Cheng, Y. et al. Improved Mutation Detection in Duplex Sequencing Data with Sample-Specific Error Profiles. 2025.07.13.664565 Preprint at 10.1101/2025.07.13.664565 (2025).

78. Li, H. Aligning sequence reads, clone sequences and assembly contigs with BWA-MEM. Preprint at 10.48550/arXiv.1303.3997 (2013).

79. Van der Auwera, G. & O’Connor, B. Genomics in the Cloud: Using Docker, GATK, and WDL in Terra. (O’Reilly Media, 2020).

80. Mergner, J. et al. Mass-spectrometry-based draft of the Arabidopsis proteome. Nature 579, 409–414 (2020).

81. Manders, F. et al. MutationalPatterns: the one stop shop for the analysis of mutational processes. BMC Genomics 23, 134 (2022).

82. Obenchain, V. et al. VariantAnnotation: a Bioconductor package for exploration and annotation of genetic variants. Bioinformatics 30, 2076–2078 (2014).

83. Lawrence, M. et al. Software for Computing and Annotating Genomic Ranges. PLOS Comput. Biol. 9, e1003118 (2013).

84. Hart, S. F. M., Alcala, N., Feder, A. F. & Harris, K. A signature-agnostic test for differences between tumor mutation spectra reveals carcinogen and ancestry effects. *Commun*. Biol. 9, 462 (2026).

